# Where Pretrained Models Fall Short: Domain-specific Deep Learning for Mitochondria and Cristae Segmentation in Volume EM

**DOI:** 10.64898/2026.11.27.769664

**Authors:** Luca Freckmann, Leonie C. Schadt, Frederieke S. Moschref, Julius N. Bahr, Yerin Kim, Sarah Muth, Anna M. Steyer, Nils Brose, Carolin Wichmann, Benjamin H. Cooper, Wiebke Möbius, Constantin Pape

**Affiliations:** Institute of Computer Science, Georg-August-University Göttingen, Germany; Department of Neurogenetics, Electron Microscopy Unit City Campus, Max Planck Institute for Multidisciplinary Sciences Göttingen, Germany; Department of Molecular Neurobiology, Max Planck Institute for Multidisciplinary Sciences Göttingen, Germany; Institute for Auditory Neuroscience and InnerEarLab, University Medical Center Göttingen, Germany; Center for Biostructural Imaging of Neurodegeneration, University Medical Center Göttingen, Germany; Göttingen Graduate Center for Neurosciences, Biophysics and Molecular Biosciences (GGNB), Georg-August-University Göttingen, Germany; Machine Intelligence in the Life Sciences, Max Planck Institute for Multidisciplinary Sciences Göttingen, Germany; European Molecular Biology Laboratory, Heidelberg, Germany; CAIMed - Lower Saxony Center for AI & Causal Methods in Medicine, Göttingen, Germany

## Abstract

Automated mitochondrial segmentation in volume electron microscopy (EM) remains difficult for rare imaging conditions. We evaluated three existing tools, MitoNet, µSAM, and SynapseNet, on neuropathological focused ion beam scanning electron microscopy (FIB-SEM) data, and on electron tomograms of diverse synapse types. For this data, pretrained models did not reach the accuracy required for quantitative analysis, missing or mis-segmenting a large fraction of mitochondria. Custom 3D U-Nets trained on a few hundred annotated mitochondria segmented most mitochondria correctly. Furthermore, we trained a model for cristae segmentation in electron tomograms. To our knowledge, this is the first method for fully automated segmentation of cristae in this imaging condition. We applied the models we developed to large EM datasets of optic nerve in proteolipid protein-deficient and wild-type mice, and to three hippocampal synapse types. The models enabled analyses across many axons and tomograms. Comparison with manual reconstructions indicated genotype-dependent segmentation biases, showing that high test-set performance does not guarantee unbiased morphometry. Overall, our results showed that domain-specific training remains essential for robust mitochondrial segmentation in rare EM conditions. Our models and analysis workflows are integrated into SynapseNet, a user-friendly image analysis tool.

**Author summary:** Mitochondria are central to energy production and metabolic regulation in cells. Their three-dimensional shape, especially the folded inner membranes called cristae, is closely tied to their function. Electron microscopy can image these structures in great detail, but tracing them by hand is very time-consuming. Several general-purpose deep learning tools now promise to automate parts of this effort. We tested three of them on less common types of images: nerves from mice with a genetic disease that damages myelin insulation around nerve fibers, and high-resolution electron tomograms of different synapse types. None of these tools was accurate enough for reliable measurements. When we trained our own models on a few hundred manually annotated examples, accuracy improved substantially, and we created what is, to our knowledge, the first fully automatic method for tracing cristae in this type of image. We then used these models to compare mitochondria in healthy and diseased nerves and across connection types. This revealed an important caveat: even an accurate model can make different kinds of mistakes in healthy and diseased tissue, which can distort biological conclusions if not checked. Our models are freely available in an easy-to-use software tool.

## Introduction

Mitochondria exhibit intricate three-dimensional (3D) architectures that are closely tied to their physiology [1]. Deciphering their architecture is therefore central to advancing our understanding of mitochondrial function. However, their complex structure presents a substantial challenge for traditional microscopy analysis. Volumetric imaging techniques, such as electron tomography and volume electron microscopy (EM), have substantially advanced our view of the subcellular landscape, but the massive scale and intricate detail of the data they produce have created a bottleneck in image analysis [2,3]. Manual segmentation of mitochondria from these large datasets is very time-consuming and prone to inter-observer variability, thus limiting the scope and scale of scientific inquiry. The manual annotation required for a single volumetric dataset can demand hundreds of expert hours, making large-scale comparative studies practically infeasible [4].

The advent of deep learning, particularly volumetric approaches such as 3D convolutional neural networks (CNNs), has enabled the automated analysis of volumetric microscopy [5–7], including the analysis of subcellular structures such as mitochondria. However, their performance is constrained by two factors: the limited availability of labeled data and the problem of domain shift, which can lead to severe drops in segmentation quality under variations in sample preparation, imaging conditions, or microscopy modalities [8–10]. Recently, foundation models for the segmentation of mitochondria in EM, in particular MitoNet [9] and µSAM [11], have been introduced to address these issues. These models were trained on large and diverse datasets [12,13] to enable segmentation without the need for retraining. They are already in wide use for practical analysis problems [9,11,14–18].

Here, we investigated MitoNet, µSAM, and SynapseNet [8,9,11], a framework for segmentation in electron tomography, when applied to mitochondrion segmentation in less common modalities and conditions, namely in neuropathological tissue and in electron tomography. We found that their pretrained networks did not yield sufficiently accurate results. Next, we annotated dedicated training data for these conditions and demonstrated high segmentation quality of custom-trained networks. Furthermore, we studied the segmentation of cristae in electron tomography, which is essential for the analysis of mitochondrion ultrastructure. Here, we found no prior fully automated methods for these imaging conditions and also demonstrated high segmentation quality resulting from training a network on dedicated annotated data. To our knowledge, the existing approaches for cristae segmentation require manual initialization, interactive annotation, aim for different imaging conditions, or do not provide an openly accessible software implementation [19–24]. Example results for all three segmentation tasks are shown in Fig. 1. We then used our segmentation networks to demonstrate two relevant applications: the analysis of the change of mitochondrial organization in the optic nerve of mice deficient for the major myelin protein proteolipid protein *(Plp*) [25] and a comparative analysis of mitochondrial organization across morphologically and functionally distinct hippocampal synapse types based on electron tomography. Overall, our findings highlight the limitations of current pretrained models for rare imaging conditions and demonstrate the continued importance of task-specific annotations and model training. In the future, the datasets and models introduced here could support the development of foundation models for EM segmentation that address a wider range of conditions.

**Figure 1:**
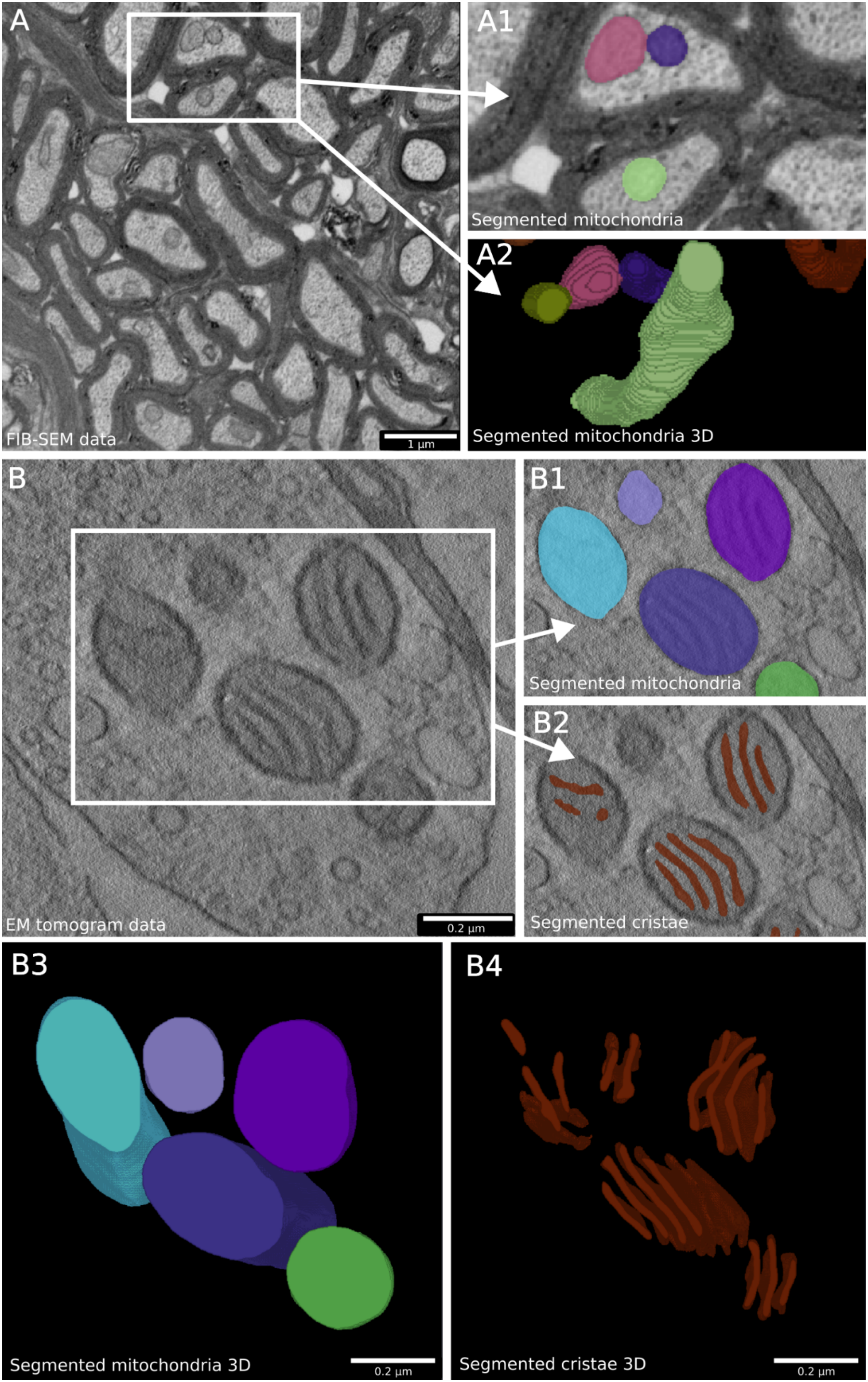
Automated segmentation and three-dimensional reconstruction of mitochondria and cristae in volume EM data. (A) Representative FIB-SEM section. (A1) Segmented mitochondria in zoom-in overlaid on the EM image and (A2) corresponding 3D reconstructions. (B) Representative electron tomogram virtual section of an endbulb of Held terminal. (B1) Segmented mitochondria and (B2) segmented cristae in zoom-in overlaid on the EM image. (B3, B4) Corresponding 3D reconstructions of mitochondria and cristae, respectively. Different colours distinguish mitochondrial instances; cristae are shown in brown.

## Results

### Custom networks remain essential for the segmentation of mitochondria in rare volume EM conditions

We aggregated and annotated data for two different conditions and imaging modalities. We chose two conditions that are less common due to a pathology and an uncommon imaging modality: i) the optic nerve of *Plp-*deficient and wild type mice imaged in volume EM and ii) different synapse types imaged in electron tomography. See Materials and Methods (<u>FIB-SEM</u>, <u>EM tomography</u>) for details.

For the FIB-SEM dataset we annotated 855 (332 WT, 523 *Plp*-deficient) mitochondria in 18 crops that were split into 16 crops for training / validation (289 mitochondria for WT, 493 for *Plp*-deficient) and 2 for testing (43 WT, 30 *Plp*-deficient). We applied the pretrained models for mitochondria segmentation from MitoNet and µSAM as well as a custom 3D U-Net to the test split. The data was resized to the native training resolution for MitoNet (from 25 × 5 × 5 nm to 30 x 8 x 8 nm, in Z × Y × X order). For µSAM the data was not resized as it was already aligned with the voxel size of its training data. Qualitative results are shown in Fig. 2 A-C and the quantitative evaluation in Fig. 2 D. The custom 3D U-Net detected most annotated mitochondria and reproduced their shapes and boundaries substantially more accurately compared to the pretrained models. Some false-positive predictions and instance-level segmentation errors remained. The results show that both pretrained models produce sparse segmentations and failed to detect most mitochondria for this data (F1-scores below 0.12), whereas the custom model detects most mitochondria and follows their shapes substantially better and achieves a segmentation of high quality (F1-score of 0.81). See Materials and Methods for details on the <u>training</u> and <u>evaluation procedure</u>.

**Figure 2:**
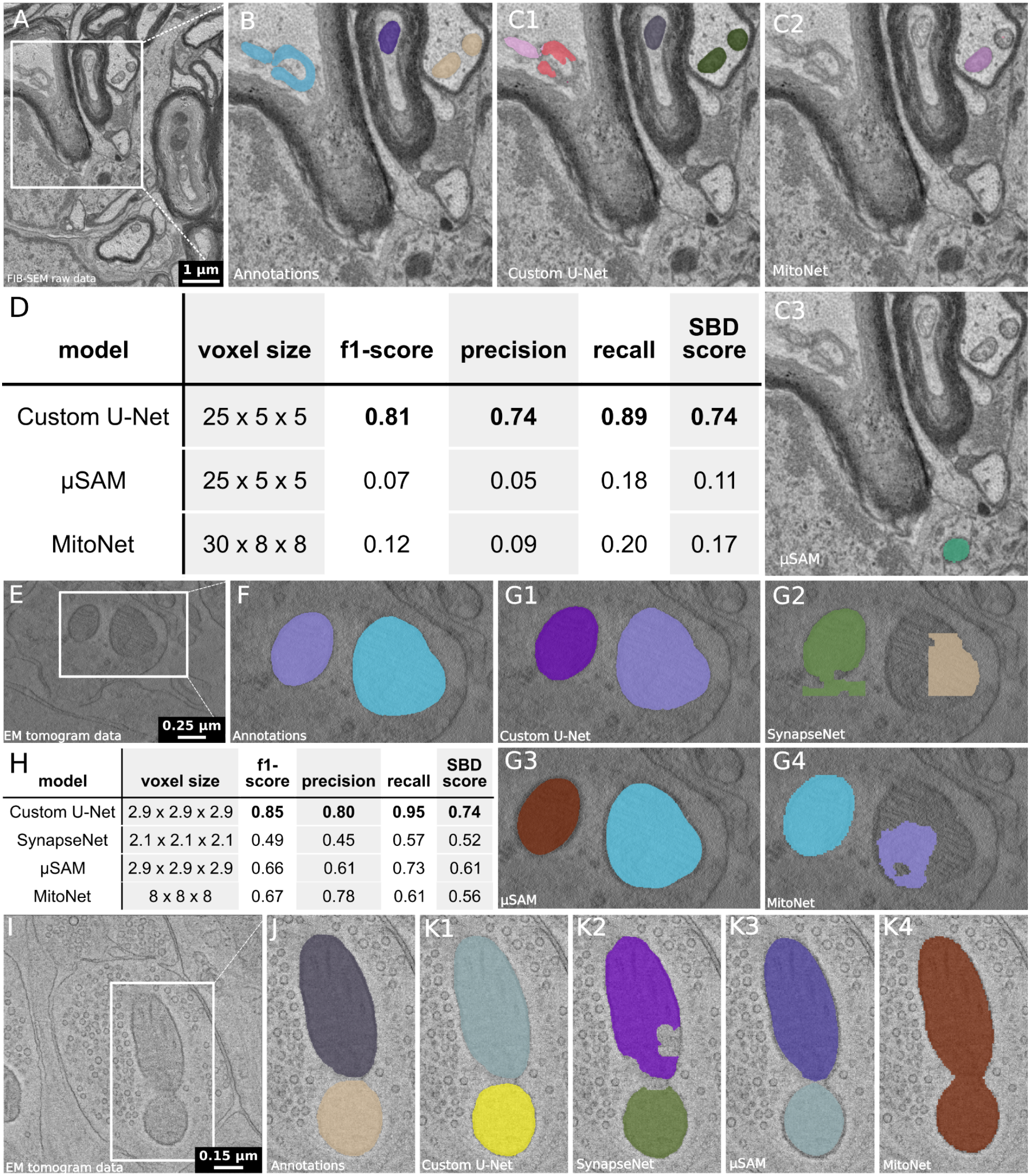
Automated mitochondria segmentation in volume EM and electron tomography. (A) Representative FIB-SEM section; the boxed region is enlarged in B–C. (B) Manual instance annotations. (C1–C3) Predictions from the custom 3D U-Net, MitoNet, and µSAM, respectively. (D) FIB-SEM test-set performance at the indicated voxel sizes in Z × Y × X. (E) Virtual section from an endbulb of Held terminal (anteroventral cochlear nucleus) with (F) mitochondrion annotations shown in the zoom-in and (G1-4) different segmentation results. (I) virtual slice from a hippocampal synapse with (J) annotations and (K1-4) different segmentation results in zoom-in. (H) Electron-tomography test-set performance. Coloured masks denote individual mitochondrial instances. Tables report F1-score, precision, recall, and symmetric best Dice (SBD) score; bold values indicate the best result for each metric.

For the electron tomography dataset, we annotated 494 mitochondria in 103 crops which we split into 79 crops containing 366 mitochondria for training and 13 crops with 69 mitochondria for validation, with the remaining 11 crops (59 mitochondria) used for testing. Tomograms were downsampled using strided subsampling, retaining every second or fourth voxel along each axis without averaging. The endbulb of Held single-axis TEM dataset was downsampled by a factor of 2, whereas data obtained from hippocampal synapses acquired by dual-axis scanning transmission electron tomography (STET) and single-axis TEM tomography were downsampled by a factor of 4. Because the volumes were not resampled to a common voxel size, the resulting effective isotropic voxel sizes spanned approximately 2.4–3.5 nm, apart from seven single-axis TEM crops at 6.2 nm. We applied pretrained models from SynapseNet, MitoNet, µSAM, and our custom 3D U-Net to the test split, with inputs resized to or close to each model’s native isotropic voxel size: 2.1 nm for SynapseNet, 8 nm for MitoNet and 2.9 nm for µSAM as well as for the custom 3D U-Net. Qualitative results are shown in Fig. 2 E–G as well as I–K and the quantitative evaluation in Fig. 2 H. The custom 3D U-Net achieved the best overall performance (F1-score of 0.85), substantially outperforming SynapseNet (F1-score of 0.49), µSAM (F1-score of 0.66), and MitoNet (F1-score of 0.67).

### A dedicated model enables automated cristae segmentation in electron tomograms

For cristae segmentation, we annotated 164 crops that we split into 135 crops for training, 14 for validation, and 15 for testing. Across all crops, the dataset contained approximately 390 mitochondria instances. Hippocampal crops were binned by a factor of 2 to an isotropic voxel size of approximately 1.7 nm, whereas endbulb of Held crops were used at their native voxel sizes of 1.2–2.2 nm. We trained two 3D U-Net models: the first was trained on a subset of SynapseNet’s mitochondrial dataset that included cristae annotations, and the second, a 3D U-Net with the same architecture, was trained on the same SynapseNet data extended with additional data from further synapse types, including endbulb of Held synapses. Both models were evaluated on the same test split. Because data from all conditions were represented in this split, the comparison primarily shows the benefit of adding training data from the further conditions, rather than generalization to unseen data. Qualitative results are shown in Fig. 3A–D, and the quantitative evaluation is summarized in Fig. 3E. The custom 3D U-Net achieved a higher F1-score than the model trained on the subset (0.76 versus 0.68), primarily due to its higher recall (0.79 versus 0.63). Although the model trained on the subset achieved slightly higher precision (0.77 versus 0.74), the custom model produced more complete cristae segmentations and a lower 95th-percentile Hausdorff distance (18.0 versus 65.4 nm), indicating closer agreement with the annotated cristae boundaries.

**Figure 3:**
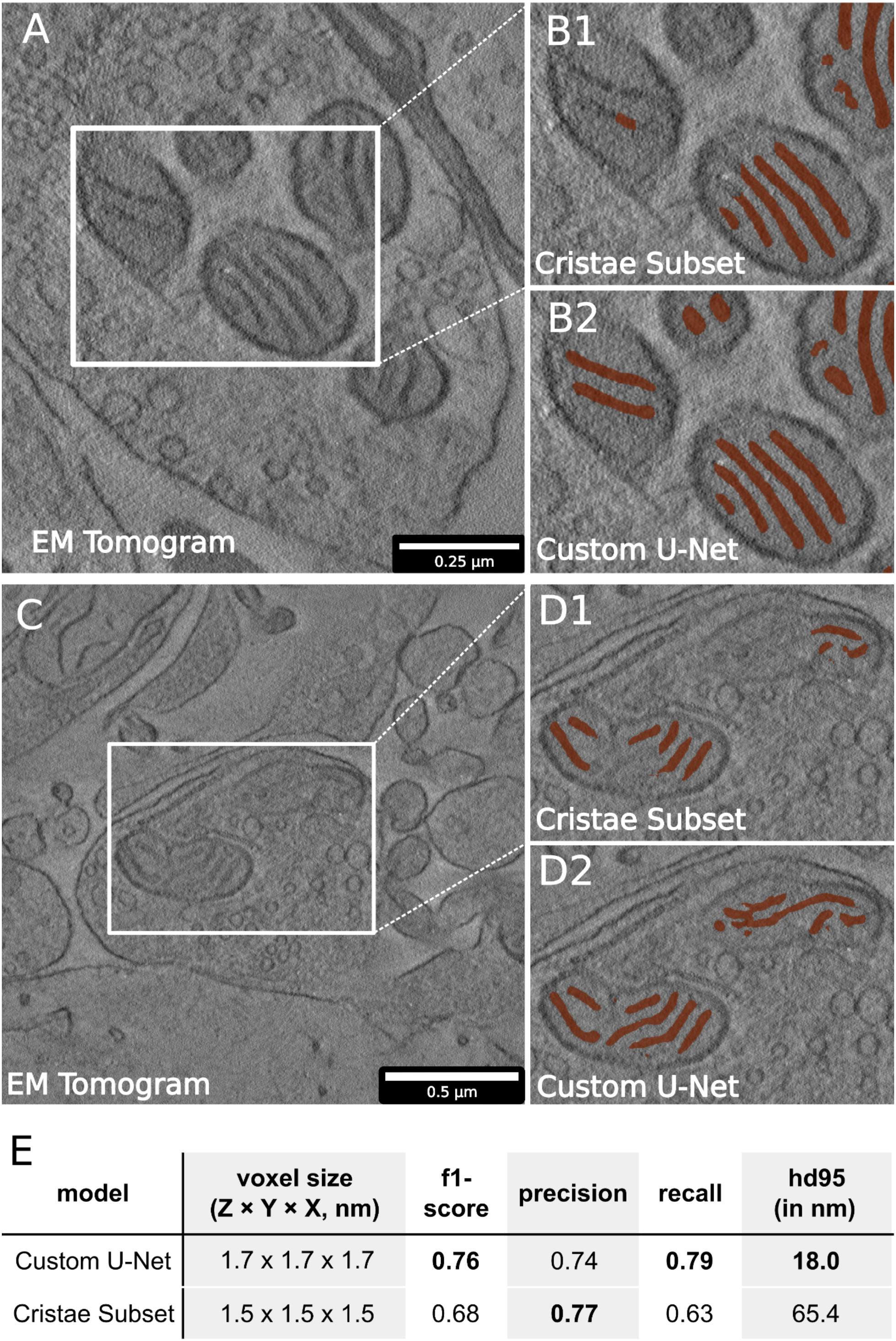
Cristae segmentation in EM tomograms. (A, C) Representative EM tomogram virtual sections; white boxes indicate the regions enlarged in (B) and (D). Scale bars: 0.25 µm (A) and 0.5 µm (C). (B1, D1) Cristae predictions from the cristae subset model and (B2, D2) the custom 3D U-Net, with segmented cristae overlaid in brown. (E) Test-set comparison of F1-score, precision, recall, and 95th-percentile Hausdorff distance (hd95, in nm) averaged across all test crops, along with the isotropic voxel size (Z × Y × X, nm) at which each model was evaluated; best values in bold. The custom U-Net achieved a higher F1-score and recall and a lower hd95, whereas the model trained on the subset achieved slightly higher precision.

### Automated morphology measurement and condition-dependent segmentation biases in axonal mitochondria analysis

Volume EM enables the reconstruction of complex 3D structures to assess changes in mitochondrial morphology and spatial organization. These features are difficult to evaluate in 2D. Proteolipid protein (*Plp*) deficiency causes demyelinating leukodystrophy in mice and models human *PLP1*-related leukodystrophy, which is characterized by myelin loss, axonal degeneration, and axonal swellings. Because mitochondria support axonal energy metabolism, transport, and structural integrity, we investigated whether *Plp*-deficiency alters mitochondrial morphology and distribution within axons. We analysed two volumes of tissue from the optic nerve, one for a wild type (WT) animal, one for a *Plp*-deficient one. We automatically segmented ten axons in each of the volumes, hereafter the automatic reconstruction (Fig. 4A). In the volume from the *Plp*-deficient animal, we deliberately selected axons without pronounced swellings, or restricted the analysis to segments free of swellings, so the results describe mitochondria outside of swellings. We compare to the manual reconstructions from Steyer et al. [25], comprising five axons from each of three WT and three *Plp*-deficient animals, in the analysis (hereafter the manual reconstruction). We quantified mitochondrial volume, sphericity, surface-to-volume ratio, nearest-neighbour distance, elongation, and flatness (Fig. 4B–G). Genotype-level interpretation was based on animal-level summaries.

**Figure 4:**
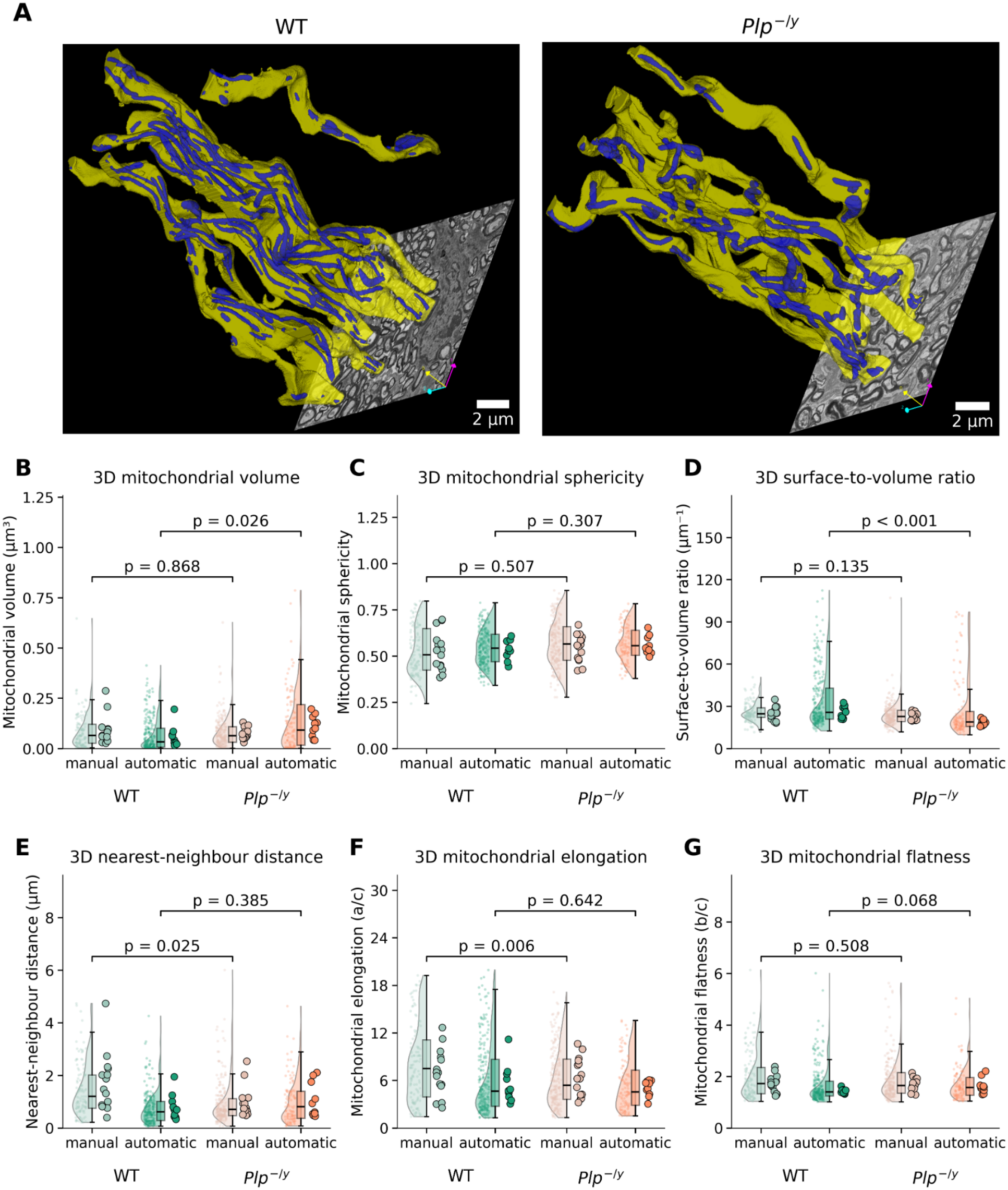
Axonal mitochondrial morphology in *Plp*-deficiency: manual (IMOD) vs automatic morphometrics. (A) Automatic 3D reconstructions of 10 axons (yellow) and their mitochondria (blue) from WT and *Plp*⁻*/ʸ* mice. Scale bars, 2 µm (nominal, perspective view). (B–G) Morphometrics from manual (pale; 3 animals × 5 axons per genotype) and automatic (saturated; 1 animal × 10 axons per genotype) segmentation within a 25 µm z-window. Small points, mitochondria; large points, per-axon medians; violins and boxes, per-mitochondrion distributions (median, quartiles, 1.5× IQR). Green, WT; orange, *Plp*⁻*/ʸ*. P-values: two-sided Mann–Whitney U, WT vs *Plp*⁻*/ʸ* within each method, on per-axon medians (B–E) or pooled mitochondria (F–G). Axons are pseudoreplicates, so p-values are exploratory.

Automatic segmentation detected 214 mitochondria in the WT and 103 in the *Plp*-deficient condition; 212 and 103, respectively, remained after exclusion of truncated and highly elongated objects identified as probable segmentation errors. Because the reconstructed axonal volumes differed (274 versus 189 µm³), raw counts were not interpreted as mitochondrial abundance.

Mitochondrial volume distributions overlapped broadly between genotypes (Fig. 4B). In the manual reconstruction, volume did not differ at either the axon level (p = 0.868) or animal level (p = 1.000). In the automatic reconstruction, median volume was higher in the *Plp*-deficient animal than in the WT animal (0.112 versus 0.036 µm³; exploratory axon-level p = 0.026). Sphericity showed no clear difference in either reconstruction (automatic: 0.544 versus 0.529, p = 0.307; manual: axon-level p = 0.507, animal-level p = 1.000; Fig. 4C). Surface-to-volume ratio was lower for the *Plp*-deficient animal in the automatic reconstruction (18.1 versus 24.7 µm⁻¹; exploratory axon-level p < 0.001), but not in the manual reconstruction (axon-level p = 0.135, animal-level p = 0.200; Fig. 4D). Nearest-neighbour distance did not differ in the automatic reconstruction (p = 0.385; Fig. 4E). In the manual reconstruction, it was shorter in *Plp*-deficient axons at the axon level (p = 0.025), but not at the animal level (p = 0.200). Because this measure depends on mitochondrial density and reconstruction boundaries, it was not interpreted independently. Elongation did not differ in the automatic reconstruction (p = 0.642; Fig. 4F). In the manual reconstruction, it was lower in the *Plp*-deficient condition only when mitochondria were pooled across animals (p = 0.006; animal-level p = 0.400). Flatness showed no clear difference in either reconstruction (automatic p = 0.068; manual pooled-object p = 0.508 and animal-level p = 0.700; Fig. 4G).

In the manual reconstruction, the three *Plp*-deficient animals had higher mitochondrial count and volume densities than the three WT animals, with overall increases of 2.1-fold and 2.0-fold, respectively. The complete separation between genotypes (p = 0.100, the minimum attainable with three animals per group) supports a consistent increase in mitochondrial load. Because individual mitochondrial volume and sphericity did not differ at the animal level, this increase primarily reflected greater mitochondrial number rather than larger mitochondria. At the pooled-object level, axonal mitochondria from *Plp*-deficient mice appeared less elongated than those from WT mice, consistent with the shorter, rounder morphology reported by Steyer et al. [25]; however, this pattern was not supported by the animal-level analysis.

Comparison with manual tracing of windows of the same length (25 µm) revealed opposing segmentation biases. Relative to manual tracing, automatic segmentation produced more, smaller objects in WT tissue (1.99-fold count density and 0.54-fold median volume) but fewer, larger objects in *Plp*-deficient tissue (0.64-fold count density and 1.31-fold median volume), consistent with fragmentation in WT and merging or missed detections in *Plp*-deficient tissue. Among manually annotated mitochondria lying inside automatically segmented axons, 39/55 in the *Plp*-deficient animal and 16/36 in the WT animal were recovered within 0.5 µm of their centroid, and matched objects were larger in the automatic segmentation (median factors 1.57 and 1.41; see Discussion).

Overall, manual reconstruction supported increased mitochondrial count and volume densities in *Plp*-deficient axons, without clear animal-level differences in individual mitochondrial size or shape. The automatic reconstruction, by contrast, showed larger mitochondria with a lower surface-to-volume ratio in the Plp-deficient animal; these differences were not confirmed in the manual reconstruction and are consistent with the segmentation biases described above, so the automatic reconstruction alone would have suggested a different phenotype. See the <u>Limitations</u> section for a discussion of limitations for this analysis.

### Comparative analysis of mitochondrial ultrastructure across different synapse types

To investigate the extent to which mitochondrial ultrastructure varies across distinct synapse types, we applied a standardized segmentation and cristae analysis pipeline to 26 electron tomograms derived from three morphologically and functionally specialized hippocampal synapse types: glutamatergic Schaffer collateral (SC) synapses (9 tomograms from 2 animals), giant mossy fiber-CA3 (MF) synapses (6 tomograms from 1 animal), and inhibitory perisomatic (PS) synapses (11 tomograms from 3 animals). After excluding mitochondria cut by the lateral (x/y) border of the tomogram, 70 mitochondria remained (SC 20, MF 18, PS 32) of which 21 were fully reconstructed in the volume (SC 7, MF 7, PS 7). Mitochondria from the same tomogram are not independent, so we compared synapse types on per-tomogram means. Representative mitochondria with their cristae segmentations from each synapse type are shown in Fig. 5A.

**Figure 5:**
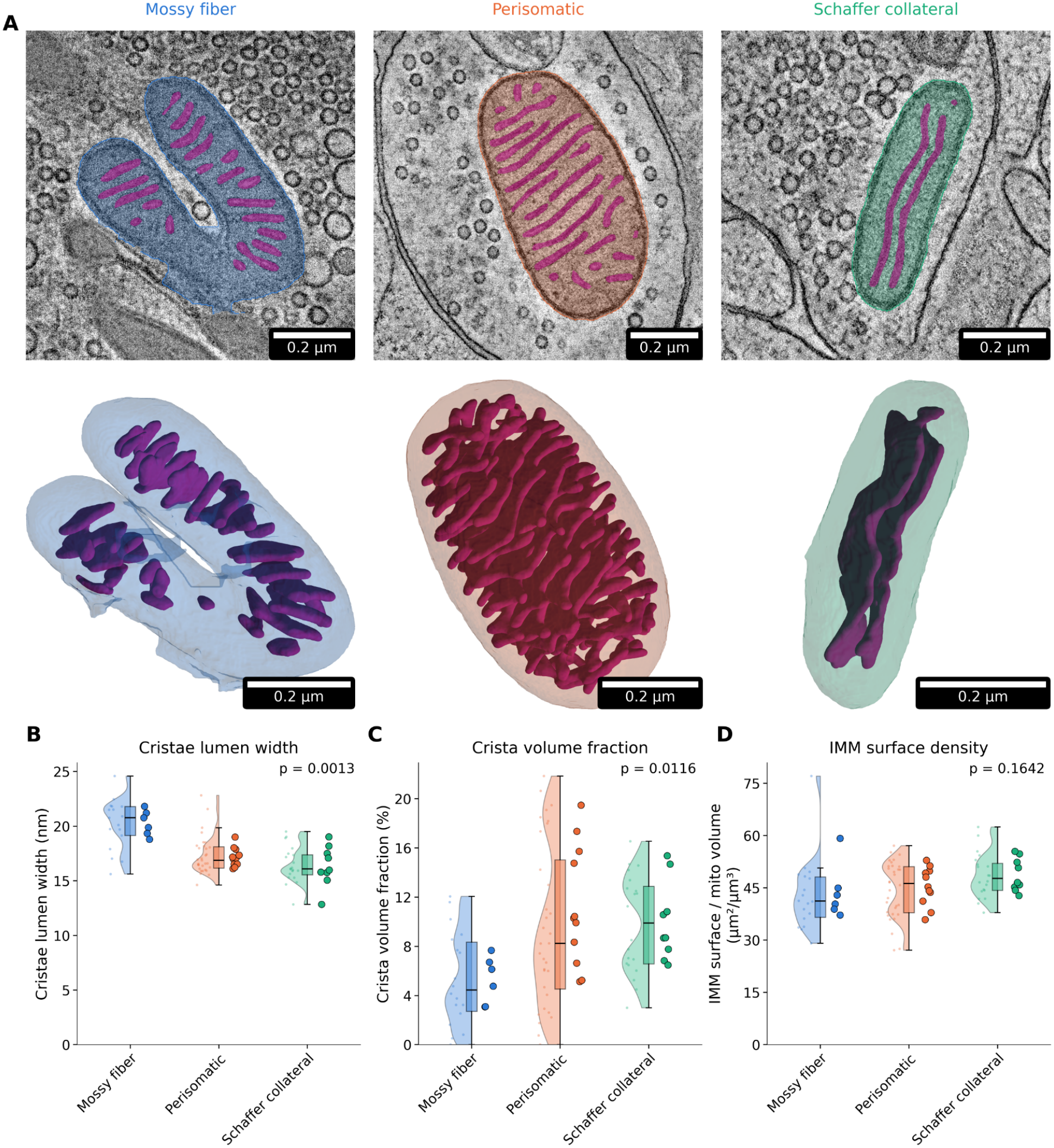
Mitochondrial and cristae morphology across hippocampal synapse types. (A) Example mitochondria from a mossy fiber (MF), perisomatic (PS) and Schaffer collateral (SC) synapse. Top, tomographic section (average of 5 slices) with the mitochondria (outline and fill) and cristae (magenta) segmentations overlaid; bottom, 3D rendering of the same mitochondria (translucent) and their cristae. Scale bars, 0.2 µm. (B–D) Crista lumen width (B), crista volume fraction (C) and inner mitochondrial membrane (IMM) surface per mitochondrial volume (D). Small points, mitochondria; large points, per-tomogram means; violins and boxes, per-mitochondrion distributions; boxes, median and interquartile range (IQR, 25th–75th percentile); whiskers, the most extreme values within 1.5× IQR of the box. Blue, MF; orange, PS; green, SC. P-values: Kruskal–Wallis across synapse types on per-tomogram means, not corrected for the three metrics.

The clearest difference was in crista lumen width (Fig. 5B). MF cristae were thicker (20.3 ± 1.2 nm, mean ± SD of tomogram means) than PS (17.2 ± 0.9 nm) and SC cristae (16.4 ± 1.8 nm; Kruskal–Wallis p = 0.001). Cristae took up a smaller fraction of the mitochondrial volume in MF (5.2 ± 1.9 %) than in PS (11.2 ± 4.9 %) and SC (10.0 ± 3.2 %; p = 0.012; Fig. 5C). For both metrics, post-hoc tests (Dunn’s, Holm-corrected) showed that MF differed from each of the other two types (lumen width: MF vs PS p = 0.008, MF vs SC p = 0.001; crista fraction: p = 0.016 and 0.021), whereas PS and SC did not differ significantly (p ≥ 0.365). Inner mitochondrial membrane (IMM) surface density (IMM surface area per mitochondrial volume) did not differ significantly between types (MF 43.9 ± 8.0, PS 45.4 ± 5.5, SC 48.7 ± 4.7 µm²/µm³; p = 0.164; Fig. 5D).

When we restricted the analysis to the 21 mitochondria fully contained in the tomogram (7 per type, MF from 5 tomograms, PS from 4 and SC from 5), only the difference in crista lumen width remained nominally significant (p = 0.043; volume p = 0.055, crista fraction p = 0.316, IMM surface density p = 0.373).

Taken together, the data suggest that mitochondria in MF synapses have a higher crista lumen width than mitochondria in PS and SC synapses and that crista volume fraction in PS and SC is higher than in MF. The higher crista volume fraction in PS synapses is consistent with the observation that approximately 60% of PS boutons in the hippocampus originate from parvalbumin-positive fast-spiking interneurons [26], which are characterized by high energy demands and increased presynaptic mitochondrial crista membrane density [27]. Limitations of this comparison are considered in the <u>Limitations</u> section.

We also investigated whether crista junctions can be reliably derived from the segmentation. To this end, we analyzed electron tomograms of 6 SC boutons, 3 MF boutons, and of 3 dendrites that were acquired with parameters chosen to accurately preserve membranes. We segmented mitochondria and cristae and then determined junctions as regions where segmented cristae and the corresponding mitochondrion boundary were close (< 12 nm, <u>Materials and Methods</u>). We analyzed the crista junction density and compared the automatically derived detections with expert annotations (Supp. Fig. 2). The results showed a moderate agreement between expert annotation and automated prediction (precision of 0.62, recall of 0.64). Overall, these observations point towards the potential to analyze cristae junctions, which are of special interest because they connect the cristae to the inner boundary membrane and are thought to regulate the exchange of metabolites [28]. However, the moderate accuracy and small sample size limit our current approach to an exploratory investigation.

## Discussion

Pretrained models perform well on volume EM data acquired with common sample preparation, imaging settings, and specimen, but conditions that are rare in their training data remain challenging. Evaluating MitoNet, µSAM, and SynapseNet on neuropathological FIB-SEM data and on electron tomograms, we found that none of these pretrained models yielded mitochondrion segmentations of sufficient quality for quantitative analysis. On the FIB-SEM data, they missed most mitochondria (F1-scores below 0.12); on tomograms, they reached F1-scores of 0.49–0.67, compared with 0.81–0.85 for our custom models. This most likely reflects a mismatch between their training data and the imaging conditions we study. MitoNet and µSAM were trained predominantly on common 2D EM and volume EM image conditions of healthy tissue [12,13]. Our tomograms, in contrast, derive from high-pressure frozen, freeze-substituted samples and are affected by the missing wedge in case of single-axis tilts or the missing pyramid in case of dual-axis tomograms, while the FIB-SEM data of the *Plp*-deficient mice contain pathological morphologies not represented in these datasets. Resolution mismatch alone is unlikely to explain the performance gap: on tomograms, MitoNet, which required substantial downsampling, performed on par with µSAM applied close to the native resolution, and both outperformed SynapseNet, the only pretrained model trained on tomograms at a comparable resolution. Because SynapseNet was trained on a subset of the tomograms used here, its lower performance more likely reflects its comparatively limited training data. Thus, matching modality and resolution is not sufficient; sample preparation, represented morphologies, training-data composition, and possibly architecture also contribute.

Custom 3D U-Nets substantially improved the performance with training datasets of approximately 400–850 annotated mitochondria per task, a substantially smaller annotation burden than manually segmenting all analysed volumes [4]. For cristae, an initial model generated pre-segmentations that experts refined; retraining on the extended dataset substantially improved recall and reconstruction completeness. To our knowledge, no publicly available, fully automated model exists for cristae in electron tomograms; existing approaches require manual initialization or interaction, or address other imaging conditions [19–24]. Because cristae morphology is tightly linked to mitochondrial physiology [1], automated cristae segmentation extends deep-learning-based EM analysis from organelles to sub-organellar ultrastructure.

The analysis of the data from the *Plp*-deficient mice illustrates both the value and the caveats of automated segmentation. Comparison with manual reconstructions from the same animals [25] suggested that the automatic segmentation made opposite errors in the two genotypes: compared with the manual reconstruction, it produced more, smaller objects in wild-type tissue, consistent with mitochondria being split, and fewer, larger objects in *Plp*-deficient tissue, consistent with mitochondria being merged or missed. Because these errors differ between genotypes, they confound the comparison of interest, and apparent morphometric differences in the automatic data were not reproduced manually. These biases restrict the automatic morphometry to a demonstration of feasibility and throughput. The replicated manual reconstructions (three animals per genotype) support increased mitochondrial load in *Plp*-deficient axons through greater mitochondrial number rather than size.

In the synapse-type comparison, proofreading of all 26 tomograms required only the removal of 9 false-positive mitochondria. The clearest result was that cristae in MF synapses had a higher lumen width than in cristae in PS and SC synapses (about 20 nm compared with 16–17 nm). This was the only difference that persisted when the analysis was restricted to mitochondria fully contained in the tomogram.

### Limitations

This study has multiple limitations. For the segmentation models, data were split at the crop level, with all animals and conditions represented in every split, so the reported performance does not demonstrate generalization to unseen animals, imaging devices, or conditions. The test sets contained two volume-EM crops and eleven tomogram crops for mitochondria, 15 tomogram crops for cristae. We did not systematically vary architecture or training-set size, so the reported performance reflects what an established recipe achieves rather than the best achievable score. The cristae model reached a moderate precision (0.74) and boundary deviations of 18 nm (average 95th-percentile Hausdorff distance, hd95), on the order of individual cristae dimensions. This matters most for fine-scale measurements such as cristae width or junction morphology; for analyses of overall cristae shape and volume, the achieved quality appears sufficient, although cristae volumes may be slightly overestimated.

The two applications have further limitations. In the analysis of effects of *Plp*-deficiency, the automatic reconstruction comprised one animal per genotype and therefore permits no genotype-level inference. In addition, 35 of the 103 mitochondria analysed automatically in the *Plp*-deficient animal lie within training crops of the segmentation model, whereas the WT animal contributed no training data. The automatic and manual axon sets overlap only partially, so differences between the two reconstructions also reflect axon sampling. The manual reference is itself imperfect: in twelve matched mitochondria, the rasterized IMOD models were generally smaller than the mitochondria visible in the raw data (automatic/manual volume ratio 1.11–1.80; manual cross-section smaller on the centroid slice in 11 of 12; see Supp. Fig. 1), so part of the size difference between the reconstructions likely stems from how the IMOD contours were traced or exported. With three animals per genotype, the smallest attainable two-sided p-value is 0.100, so no genotype comparison can reach the 0.05 threshold. We also analysed only axons or segments without pronounced swellings, so the results do not describe mitochondria within swellings. In the synapse-type comparison, 49 of the 70 analysed mitochondria extend beyond the tomogram in z, so their volumes are lower bounds and the other measures describe only part of the organelle. Each synapse type was sampled from one to three animals, and all MF tomograms come from a single animal, so synapse type cannot be separated from animal and preparation. Finally, the cristae segmentation was used without manual correction, because correcting crista boundaries in all 26 tomograms would have taken nearly as long as annotating them. The thickness measurements therefore rest on automatically placed boundaries whose deviations (hd95) exceed the observed differences. We therefore regard the synapse-type differences as descriptive; confirming them requires manual thickness measurements in a subset of tomograms and data from more animals. Crista junction identification based on the distance to the inner mitochondrial membrane proved only moderately accurate; a reliable analysis of junctions would either require proof-reading of the detection obtained via the current approach or a dedicated machine learning model to predict junction locations.

In both applications, automated segmentation made analyses at this scale feasible, but high test-set performance did not guarantee unbiased morphometry. Broader community datasets like GigaDB [29], including MitoEM 2.0 [30], and the datasets released here, should help extend the coverage of future foundation models. In the meantime, we recommend a staged workflow: first evaluate a pretrained model; if necessary, apply domain adaptation [31] or train a dedicated model on a modest condition-specific dataset; and validate derived morphometric measurements against representative manual reconstructions. We provide these training and adaptation workflows through the SynapseNet software [8].

## Materials and Methods

### Animals

All experiments were performed in compliance with the national animal care guidelines and were approved by animal welfare of the University Medical Center of Göttingen (for endbulb of Held experiments) and the State of Lower Saxony (for endbulb of Held experiments: Azs: 19-3133, 19-3134). For the procedure of sacrificing *Plp*-deficient and wildtype control mice for the subsequent preparation of tissue for FIB-SEM analysis, all regulations given in the German animal welfare law (TierSchG §4) are followed. Since this is not an experiment on animals according to §7 Abs. 2 Satz 3 TierSchG., no specific review and approval notification is required for this part of the study. All procedures were supervised by the animal welfare officer and the animal welfare committee for the Max Planck Institute for Multidisciplinary Sciences, Göttingen, Germany. The animal facility at the Max Planck Institute for Multidisciplinary Sciences is registered according to §11 Abs. 1 TierSchG. C57BL/6N mice used for the hippocampal STEM tomograms (organotypic slice cultures) were killed in accordance with § 4 TierSchG together with § 2 Satz 2, Anlage 1, Abschnitt 2 and Anlage 2 TierSchVersV. As killing is not an experiment on animals according to the German Animal Welfare Law, their scientific use was internally registered at the institutional Animal Welfare Office under the license 24_BCO_0002. Mouse breeding and transcardial perfusion for the hippocampal single-axis TEM tomograms were performed with permission of the Niedersächsisches Landesamt für Verbraucherschutz und Lebensmittelsicherheit (LAVES; 33.19.42502-04-15/1817 and 33.19-42502-04-18/2756), as reported by Maus et al. [32]

### Data acquisition - FIB-SEM

Previously acquired focused ion beam–scanning electron microscopy (FIB-SEM) datasets of optic nerves from wild-type (WT) and proteolipid protein-deficient (*Plp*-deficient) mice were reanalysed in this study; no new animals were used and no new volume-EM data were acquired. Animal handling, specimen preparation, and FIB-SEM acquisition were performed as described by Steyer et al. [25]. Briefly, optic nerves of *Plp*-deficient mice maintained on a C57BL/6N background and WT littermates were dissected at postnatal day 75, immersion-fixed in Karlsson-Schultz phosphate buffer containing 2.5% glutaraldehyde and 4% formaldehyde, processed using a modified reduced osmium-thiocarbohydrazide-osmium protocol with en bloc uranyl acetate staining, and embedded in Durcupan. Samples were imaged using a Crossbeam 540 FIB-SEM instrument (Carl Zeiss Microscopy) with an energy-selective backscattered-electron detector at an accelerating voltage of 1.5 kV. The resulting datasets had a voxel size of 25 × 5 × 5 nm (10 × 5 × 5 nm for animal 4015). Image-stack preprocessing was performed in Fiji. Serial images were registered using the scale-invariant feature transform algorithm, cropped, intensity-inverted, smoothed using a Gaussian filter (sigma of 1 pixel), and contrast-enhanced by contrast-limited adaptive histogram equalization, following Steyer et al. [25].

### Data acquisition - EM tomography

The tomograms used here comprise single-axis transmission EM (TEM) and dual-axis scanning transmission EM (STEM) data and include the single-axis TEM dataset described in Muth et al. [8]. The data comprise tomograms of hippocampal Schaffer collateral, mossy fiber, and perisomatic synapses, as well as endbulb of Held synapses in the anteroventral cochlear nucleus, all prepared by high-pressure freezing followed by freeze substitution.

Hippocampal samples for STEM tomography were organotypic slice cultures prepared from mice at postnatal days 3–5 and high-pressure frozen after 28 days in vitro; tomograms were acquired from 750-nm epoxy sections. Hippocampal tilt series were acquired by dual-axis scanning transmission electron microscopy (STEM) on a 200-kV Talos F200 G2 microscope (Thermo Fisher Scientific) over the same angular range and increment, with orthogonal tilt axes and a voxel size of approximately 0.9 nm. Further hippocampal tomograms, used only for the mitochondria model, were taken from the single-axis TEM dataset of Maus et al. [32]. They derive from organotypic hippocampal slice cultures and, for one tomogram, from a transcardially perfusion-fixed mouse; all samples were high-pressure frozen and freeze-substituted. Tilt series were acquired on a 200-kV JEM-2100 transmission electron microscope (JEOL) with an Orius SC1000 camera (Gatan) at 30,000× magnification over a tilt range of ±60° in 1° increments using SerialEM, resulting in a native voxel size of approximately 1.6 nm. Tomographic volumes were reconstructed by weighted back-projection using etomo from the IMOD software package. Further details on sample preparation and acquisition are provided in Muth et al. [8] and the original studies associated with the respective datasets [32–36].

For the endbulb of Held samples, parasagittal vibratome sections of the anteroventral cochlear nucleus were freshly prepared, immediately high-pressure frozen using a HPM100 (Leica Microsystems), and freeze-substituted using an AFS2 (Leica Microsystems) as described in Hintze et al. [36]. Single-axis transmission electron microscopy tilt series of endbulb of Held synapses were acquired either using a 200-kV JEM-2100 or a 200-kV JEM-2100Plus electron microscope (JEOL) over a tilt range of ±60° in 1° increments using SerialEM. Endbulb of Held tilt series were acquired on the JEM-2100 with a Gatan camera, resulting in native voxel sizes of 1.2 – 2.2 nm; those used for the mitochondria model ranged from 1.2 to 1.7 nm. These mitochondria were imaged and segmented in Hintze et al. 2024 [36]. Further endbulb of Held tilt series, used only for the cristae model, were acquired on the JEM-2100Plus at 12,000× magnification using a 20 MP XAROSA bottom-mount CMOS TEM camera (Emsis), resulting in a native voxel size of 0.9 nm, 1.8 nm after 2x binning.

### Annotation and dataset splitting

Ground truth annotations for mitochondria and cristae were generated by the experts that acquired the respective datasets. For electron tomograms, mitochondria and cristae were manually annotated in IMOD. Segmentations for mitochondria and their cristae of the endbulb of Held synapses were partially taken from Hintze et al. 2024 [36]. Annotators selected regions of interest (crops) typically containing between one and ten mitochondria and manually delineated the mitochondrial boundaries within them. In a second annotation iteration, initial cristae segmentations were generated using a preliminary model and subsequently manually refined by the experts.

The electron tomography dataset comprised 494 mitochondria in 103 crops, split into 79 crops (366 mitochondria) for training, 13 crops (69 mitochondria) for validation, and 11 crops (59 mitochondria) for testing. The cristae dataset comprised 164 crops containing approximately 390 mitochondria, split into 135 crops for training, 14 for validation, and 15 for testing.

For FIB-SEM volumes, mitochondria were manually annotated using napari [37] across regions selected via a grid applied to the full volume; only regions that were in focus and that contained clear mitochondrial morphology were chosen for annotation.To construct data splits, overlapping FIB-SEM crops were assigned exclusively to the training set. Training, validation, and test splits were balanced to ensure that data from all animals (4007 and 4009 for FIB-SEM) and laboratories for the EM tomography data were represented across all three splits.

In total, the FIB-SEM dataset comprised 855 annotated mitochondria (332 WT, 523 *Plp*-deficient) in 18 crops; 16 crops (782 mitochondria; 717 for training, 65 for validation) were used for training and validation and 2 crops (73 mitochondria) for testing.

### U-Net architecture and training

#### Network architecture

Mitochondria were segmented using anisotropic 3D U-Nets [6]. Both networks accept one-channel input volumes and produce two output channels, one predicting foreground probability, the other boundary probability. The initial feature width is 32 and doubles at each subsequent resolution level. A sigmoid activation is applied independently to the two output channels. The tomogram model uses four downsampling stages with scale factors (1,2,2), (2,2,2), (2,2,2), (2,2,2), where dimensions are ordered as Z × Y × X. Thus, the first downsampling operation preserves the resolution along the z-axis while reducing the lateral resolution by a factor of two. All subsequent downsampling operations are isotropic. The FIB-SEM model also uses four downsampling stages with scale factors (1,2,2), (1,2,2), (2,2,2), (2,2,2). Consequently, the first two downsampling operations preserve the z-resolution, whereas the remaining two operations are isotropic. Cristae were segmented using a model architecturally almost identical to the tomogram mitochondria-segmentation network with an addition of a second input channel. This input channel expects a binary mask of the mitochondria in the tomogram. For all other aspects the cristae models trained for this paper were identical to the mitochondria model for tomograms.

#### Target generation and loss

Instance annotations were converted into two binary target channels: a mitochondrial foreground mask and an instance-boundary mask. A Dice loss was calculated separately for each output channel, and the channel-wise losses were summed to obtain the training objective, which was also used to monitor validation performance.

#### Preprocessing, patch sampling, and augmentation

Input intensities were normalized independently for each sampled patch using the 1st and 99th intensity percentiles. The same patch-wise normalization was applied during inference. For the FIB-SEM data, regions with an intensity value of 255, which commonly represented artifacts at tile or volume borders, were set to zero before percentile normalization.

Training patches were sampled randomly, and patches without any annotated mitochondrion were rejected with a probability of 0.95. The tomogram model was trained using patches of 32 × 256 × 256 voxels and a batch size of eight, whereas the FIB-SEM model used patches of 32 × 512 × 512 voxels and a batch size of four.

Data augmentation was restricted to random flips along each of the three axes, applied independently with a probability of 0.5 and identically to the raw data and corresponding labels. No rotations, affine or elastic transformations, blurring, noise addition, or contrast augmentations were applied.

#### Optimization

All models were optimized in full precision using AdamW with an initial learning rate of 10⁻⁴. The learning rate was halved after five validation epochs without improvement of the validation Dice loss. Both models were trained for up to 100,000 iterations, with early stopping after 15 validation epochs without improvement. Training was performed on a single NVIDIA A100 GPU with 80 GB of memory. All networks were implemented and trained with torch-em (Zenodo DOI: 10.5281/zenodo.22043100).

#### Inference

For inference, each crop was rescaled to the median voxel size of the model’s training data (2.9 nm and 1.7 nm isotropic for mitochondria and cristae in tomograms respectively). The mitochondria segmentation model for the FIB-SEM data used the original voxel size of 25 × 5 × 5 nm. Foreground and boundary probabilities were predicted in tiles of 32 × 256 × 256 voxels (z, y, x; halo 4 × 32 × 32) for ET and 32 × 512 × 512 voxels for FIB-SEM (z, y, x; halo 4 × 64 × 64). Instances were obtained by a seeded watershed. Seeds were connected components of voxels with a foreground probability above 0.5 that lay more than 6 voxels (ET) or 1 voxel (FIB-SEM) from the predicted boundaries. The watershed was restricted to voxels whose summed foreground and boundary probability exceeded 0.5. Instances that were smaller than the adjustable threshold of 50,000 voxels for mitochondria in tomograms, or 1,000 voxels for mitochondria in FIB-SEM data, were discarded. Holes were then filled and each instance was smoothed by morphological closing. Added voxels that would have created a tunnel through an instance were rejected, so that adjacent parts of a curved mitochondrion were not fused.

For cristae, the tomogram was rescaled to 1.7 nm. The cristae model received the tomogram and the binary mitochondria mask as two input channels (tiles 32 × 256 × 256, halo 8 × 64 × 64). The foreground probability was thresholded at 0.5 inside the mitochondria, and connected components smaller than 2,000 voxels (1.1 × 10⁴ nm³) were removed.

### Reference methods and evaluation

#### Reference methods

We compared the proposed mitochondria segmentation models with the following approaches: µSAM and MitoNet on both datasets, and the pretrained mitochondria model provided by SynapseNet on the tomograms. All methods were applied to the same test volumes, which were excluded from model training and hyperparameter selection. The tomogram test split is a superset of the SynapseNet test split, so none of the test crops were used to train the pretrained SynapseNet model. No manual corrections were made to any segmentation.

µSAM [11] provides microscopy-specific functionality based on the Segment Anything Model (SAM). We applied µSAM with the ViT-B model finetuned on electron microscopy organelle data (vit_b_em_organelles) in automatic segmentation mode. FIB-SEM volumes were used at their native voxel size (25 × 5 × 5 nm), which already matches the voxel size of the µSAM training data; tomograms were resampled to 2.9 nm isotropic. Each section was segmented in 2D; sections larger than 1024 × 1024 pixels were processed with tiled prediction (tile size 768, halo 128 pixels), and smaller sections were padded to 1024 × 1024 so that µSAM processed all images at their original scale.

MitoNet [9] is a general-purpose deep-learning model for mitochondria instance segmentation in volume electron microscopy. We applied the publicly available pretrained model MitoNet_v1 checkpoint through the empanada inference engine, using the preprocessing (intensity normalization with mean 0.57571 and standard deviation 0.12765, padding to a multiple of 16) and the default confidence, non-maximum-suppression and size thresholds. Volumes were resampled to an effective voxel size of 8 nm lateral extent, processed as two-dimensional sections along the xy plane and assembled into three-dimensional instances by the engine’s post-processing.

We additionally evaluated the pretrained mitochondria segmentation model (checkpoint “mitochondria”) distributed with SynapseNet [8]. This model was trained on a subset of the electron tomograms used here [8], none of which are part of our test split, and predicts mitochondrial foreground and boundary probabilities. Before inference, input volumes were rescaled by the ratio of their voxel size to the model’s training resolution 2.1 nm isotropic, following the original implementation. We used the default segmentation parameters from SynapseNet.

As a baseline for cristae segmentation, we used a 3D U-Net with the same architecture and inputs as the custom cristae model (tomogram crop and binary mitochondria mask), trained only on the subset of the SynapseNet mitochondria dataset [8] that includes cristae annotations. The custom cristae model was trained on the same subset extended with annotated data from two further laboratories. Both models were evaluated on the same 15 test crops.

#### Evaluation metrics

Mitochondria were evaluated at the instance level. The overlap between two binary masks P and G was quantified with the Dice coefficient,

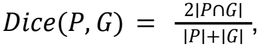

where *P* and *G* denote a predicted and a ground-truth mask. The Dice coefficient ranges from 0 to 1, with larger values indicating greater spatial agreement.

Instance-level performance was evaluated by matching predicted and annotated mitochondria according to their intersection over union (IoU),

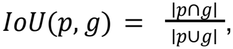

Predicted and ground-truth instances were matched one-to-one by a greedy, overlap-based assignment using IoU as the matching criterion, with a threshold of 0.5, so that no instance was assigned more than once. Instance precision, recall, and the F1 score were then calculated as

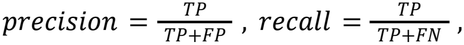

and

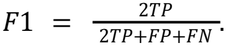

The instance F1 score primarily measures whether individual mitochondria were detected and correctly separated. It penalizes false splits, which produce additional unmatched predictions, and false merges, which prevent multiple annotated instances from being matched independently.

To quantify morphological agreement without relying exclusively on a fixed IoU threshold, we additionally computed the symmetric best Dice (SBD) score from Scharr et al. [38]. For each volume v, with predicted instances *P_v_* and annotated instances *G_v_*, we computed

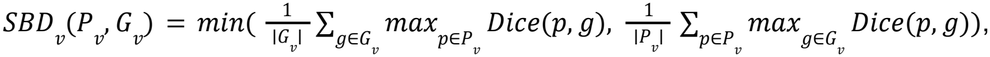

where Dice, defined above, is evaluated on the binary masks of the two instances; volumes with no predicted or no annotated instances were assigned *SBD_v_*= 0. The reported SBD is the unweighted mean of *SBD_v_* across volumes. This metric captures the quality of individual instance shapes while penalizing both over- and under-segmentation.

All mitochondria metrics were computed per test crop and then averaged across crops, separately for each dataset (11 tomogram crops, 2 FIB-SEM crops).

Cristae, which are segmented as a binary mask, were evaluated at the voxel level on the full foreground masks of each test crop. The Dice coefficient defined above is reported as the voxel-level F1-score, together with voxel-level precision and recall computed analogously from voxel counts. All cristae metrics were averaged across the 15 test crops.

To quantify the spatial agreement between predicted and annotated cristae boundaries, we additionally computed the 95th-percentile Hausdorff distance (hd95). Let

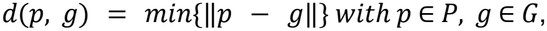

denote the distance from a set of points P to a set of points G. Then the directed Hausdorff distance from a set of points P to a set of points G is defined as follows

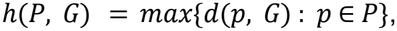

that is, the largest distance from any point in P to its nearest neighbour in G. The symmetric Hausdorff distance is obtained as *HD*(*P*, *G*) = *max*{ℎ(*P*, *G*), ℎ(*G*, *P*)}. Because the maximum operation renders the standard Hausdorff distance highly sensitive to isolated outlier voxels, we used the robust 95th-percentile variant, in which the maximum is replaced by the 95th percentile of the directed distances:

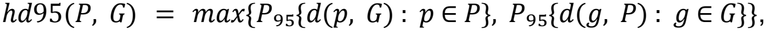

where P₉₅ denotes the 95th percentile over the respective point set. Since the cristae segmentation is binary, hd95 was computed on the full foreground masks rather than per instance, separately for each test crop. In contrast to voxel-level overlap metrics, hd95 quantifies boundary agreement in spatial units and directly reflects deviations of predicted structures from the annotated boundaries, including both missed and spurious protrusions. Lower values indicate closer agreement with the ground-truth boundaries. hd95 is reported in nm.

### Data analysis and statistics

#### Overview and datasets

Segmentation performance was evaluated as described under “Evaluation metrics”. Two sample analyses were performed: (i) a morphometric analysis of mitochondria in optic-nerve axons of *Plp*-deficient and wild-type mice, based on manual IMOD reconstructions (three animals per genotype *Plp*-deficient: 4005, 4007, 4015; WT: 4009, 4010, 4016 five axons each) and on automatic segmentations (one animal per genotype, 4007 and 4010, ten axons each); and (ii) a comparative analysis of mitochondrial organization across synapses of three different types based on electron tomography.

#### Mitochondrial morphometrics - FIB-SEM

Manual IMOD models were rasterized to voxel labels by densifying the traced contours (imodmesh -s -P, imodfillin -e) and filling the resulting closed contours under IMOD’s even-odd nesting rule; all morphometrics were then computed in Python, not in IMOD. For each mitochondrial object we computed volume (voxel count × voxel volume) and Wadell sphericity (Ψ = π^(1/3)(6*V*)^(2/3)/*A*), with surface area A obtained by marching cubes on the binary mask (isolevel 0.5, physical voxel spacing, no mesh smoothing). Principal component analysis was applied to the voxel coordinates of each object after scaling to physical units, yielding the standard deviations σ₁ ≥ σ₂ ≥ σ₃ along the principal directions; elongation (σ₁/σ₃) and flatness (σ₂/σ₃) were derived from these. Objects excluded by quality control (touching the volume boundary, outside the raw field of view, or with elongation ≥ 20) were omitted from all morphometric analyses; axons containing no surviving object, or with a mitochondrial volume fraction > 1, were excluded.

Two systematic biases were quantified (see Discussion). First, surface-derived quantities are resolution-dependent: on a synthetic ellipsoid of fixed physical size, marching-cubes sphericity was 0.75 at 25 nm axial sampling and 0.81 at 10 nm, whereas volume and elongation varied by < 0.2%. Sphericity and surface-to-volume ratio are therefore not directly comparable between animal 4015 and the remaining animals; volume-, count-, and ratio-based metrics are unaffected. Second, marching cubes on unsmoothed binary masks overestimates surface area (+9.2% for a digital sphere of radius 10 voxels, giving a sphericity of 0.91 rather than 1.0), so sphericity is interpreted on a relative scale only.

Because mitochondria are nested within axons and axons within animals, animal-level summaries were used for genotype-level inference; axon- and object-level comparisons are reported as exploratory. Animal-level summaries were computed as the pooled value per animal for density metrics (total mitochondrial count or volume divided by total reconstructed axonal volume across all five axons) and for size, shape and spacing metrics as the median of the five per-axon medians (volume, sphericity, surface-to-volume ratio, nearest-neighbour distance) or the median across all qualifying objects of that animal (elongation, flatness), following the level at which each metric is tested in Fig. 4, restricted in every animal to a 25 µm axial window. Differences between genotypes were assessed using two-sided Mann–Whitney U tests on mitochondrial volume fraction, count density, and the animal-level summaries of mitochondrial volume, sphericity, surface-to-volume ratio, nearest-neighbour distance, elongation, and flatness. The significance threshold was α = 0.05 and exact p-values are reported; no correction for multiple comparisons was applied, so p-values are descriptive. With three animals per genotype the minimum achievable two-sided p-value is 0.100.

Comparisons involving the automatic dataset, which comprised one animal per genotype, are purely descriptive. Automatic and manual axon sets overlap only partially (3 of 10 automatic axons in 4007 and 1 of 10 in 4010 coincide with a manually traced axon), so automatic-versus-manual differences confound segmentation method with axon sampling and are reported descriptively only. FIB-SEM training, validation and test crops were derived from two animals, 4007 (*Plp*-deficient) and 4009 (WT); the analysed WT animal (4010) contributed no training data. Of the 103 mitochondria analysed automatically in 4007, 35 (34%; 39% of mitochondrial volume) had their centroid inside a training crop. Their morphometrics did not differ from those of the remaining 68 mitochondria (two-sided Mann–Whitney U tests, uncorrected; smallest p = 0.074, flatness; all rank-biserial |r| ≤ 0.22), although with these sample sizes the comparison could detect only medium or larger differences.

#### Comparative analysis across synapse types - ET

Electron tomograms of hippocampal Schaffer collateral (SC), giant mossy fiber (MF), and perisomatic (PS) synapses were analysed. This comprised 26 crops from new tomograms (6 MF from 1 animal, 11 PS from 3 animals, 9 SC from 2 animals). All tomograms had an isotropic voxel size of 0.9 nm and a lateral extent of 1,598–2,048 pixels (1.4–1.8 µm). In 11 tomograms (6 MF, 1 PS, 4 SC), slices with reconstruction artifacts at the top and bottom of the volume (30–130 slices per tomogram) were removed. This left 431–567 slices (375–493 nm) per tomogram.

Segmentations of 7 tomograms (4 PS, 3 SC) were altered during proofreading. This removed 9 false positive mitochondria together with their cristae; no other edits were made.

Mitochondria touching a lateral (x or y) face of the volume were excluded, because the field of view cuts them off. Mitochondria touching the top or bottom (z) face were kept, because at a tomogram thickness of 375–493 nm excluding them would have removed most mitochondria. Of 164 segmented mitochondria, 70 were analysed: MF 18 of 41, PS 32 of 67 and SC 20 of 56, with 1–6 per tomogram. Of these, 49 touch a z face (MF 11, PS 25, SC 13), so their volumes are lower bounds.

All measurements were made per mitochondrion at the original voxel size with the cristae analysis of SynapseNet. Mitochondrial volume was calculated as the voxel count multiplied by the voxel volume. Crista volume fraction was defined as the total reconstructed crista volume within a mitochondrion divided by its reconstructed (sub)volume. The inner boundary membrane was approximated by eroding each mitochondrial mask by 8 nm in two dimensions, slice by slice, and extracting the surface of the eroded interior. Inner mitochondrial membrane (IMM) area was calculated as the sum of this surface area and both faces of the crista surfaces, measured using marching-cubes meshes. IMM surface density was defined as the IMM area divided by mitochondrial volume.

Crista thickness was estimated as twice the mean Euclidean distance-transform value at local maxima approximating the crista medial axis. It was undefined for mitochondrial subvolumes without cristae, which included one mossy-fiber and one perisomatic mitochondrion.

Mitochondria are nested within tomograms, and tomograms within animals. Mitochondria from one tomogram are not independent, and tomograms contributed different numbers of mitochondria. Each metric was therefore averaged per tomogram, and the tomogram was the unit of analysis (n = 6 MF, 11 PS, 9 SC). Comparisons among synapse types were treated as exploratory because animal and synapse type were confounded. A mixed-effects model with animal as a random effect is therefore not identifiable for this design, and differences between synapse types are reported as descriptive rather than inferential. Types were compared with a Kruskal–Wallis test on the tomogram means, followed by Dunn’s post hoc test with Holm correction for the three pairwise comparisons. P values were not corrected across the four metrics.

#### Crista junction analysis - ET

Crista junctions (Supplementary Figure 2) were analysed as a demonstration in a separate dataset of 12 tomograms from one animal (organotypic hippocampal slice cultures, high-pressure frozen and freeze-substituted; 500-nm sections; dual-axis STEM, ±60° in 1° increments; voxel size 0.87 nm): 3 of MF boutons, 6 of SC boutons and 3 of dendrites. Mitochondria and cristae were segmented and proofread as above. MF and SC mitochondria touching a lateral face were excluded; dendritic mitochondria were kept, because most cross the field of view. Junctions were detected as crista regions within 12 nm of the inner boundary membrane (here a 10 nm shell computed in 3D) that lie near an end of the crista skeleton. Membranes nearly parallel to the section plane are poorly resolved because of the missing wedge, so junctions were analysed only where the inner boundary membrane normal (gradient of the Gaussian-smoothed mitochondrial lumen, σ = 5 nm) points more than 30° away from the z axis (verifiable zone; this excluded 35–43% of the membrane area per type). Junction density was the number of verifiable junctions divided by the verifiable membrane area; junctions per cristae membrane area extrapolated this density to the whole inner boundary membrane and divided by the crista surface area. For validation, an expert annotated five dendritic mitochondria in napari: first blind to the detections, marking only junctions that could be verified without doubt, then by reviewing every detection. Manual points and detections were matched one-to-one within 20 nm (Hungarian algorithm). Precision and recall against the blind annotation were computed in the verifiable zone only. All tomograms derive from one animal, so values are reported descriptively and no statistical tests were performed.

## Code and data availability

The segmentation and morphology analysis we implemented is fully integrated with SynapseNet [8] (version 0.6.0), a user-friendly tool for the analysis of electron microscopy data. This includes the networks for mitochondrion segmentation in FIB-SEM and electron tomography and the model for crista segmentation. We also deposited these three models on BioImage.IO [39], a repository for sharing deep learning networks for bioimaging data, as affable-zebra, brave-hedgehog, and gorgeous-eagle. The FIB-SEM volumes of animals 4005, 4007, 4009, 4010, 4015, and 4016 reanalysed from Steyer et al. [25] are available on EMPIAR under accession IDs EMPIAR-11214, EMPIAR-14191, EMPIAR-11216, EMPIAR-11238, EMPIAR-14192, and EMPIAR-14199. The data used to train and evaluate the different neural networks in this study was deposited on BioImageArchive under S-BIAD4658. It is currently embargoed and will be made available after acceptance of this manuscript and parallel work that uses data used in this study to investigate synapse biology.

## Acknowledgements

We would like to thank Anika Hintze for providing manual annotations of mitochondria of tomograms from endbulbs of Held terminals as published in Hintze et al. 2024 [36].

This work was supported by the German Research Foundation (Deutsche Forschungsgemeinschaft, DFG) through grants to CP, CW, and BHC under Germany’s Excellence Strategy—EXC 2067/1-390729940 to CP and Collaborative Research Centres (CRC) CRC1286/C10 to CP, CRC1286/A04 to CW, CRC1286/A01 to BHC, CRC1690/A09 to CP, and CRC1690/A05 to CW. LCS was funded by the German Research Foundation (DFG) as part of the DFG FOR2848, MO 1084/2-2, project 401510699. This work was also supported by the Ministry of Science and Culture of Lower Saxony through funds from the program zukunft.niedersachsen of the Volkswagen Foundation for the ‘CAIMed – Lower Saxony Center for Artificial Intelligence and Causal Methods in Medicine’ project (grant no. ZN4257). NB was supported by an ERC Synergy Grant 951515 – MicroCOPS. The focused ion beam-scanning electron microscope, Crossbeam 540 (Carl Zeiss Microscopy GmbH), was funded by the Deutsche Forschungsgemeinschaft (DFG) – Project number EXC 171/FZT 103. The transmission electron microscope JEOL JEM2100Plus was procured as part of the UMG’s project “ETomoH&H: Elektronentomografie an Herz und Hirn” to CW. As part of the Union’s response to the COVID-19 pandemic (REACT-EU) this project was co-financed by the European Union and funded by the Lower Saxony Multifondsprogramm with funds from the “Europäischen Fonds für regionale Entwicklung (EFRE)” and the State of Lower Saxony, as well as the UMG. The transmission electron microscopes JEOL JEM1011 and JEM2100 were funded by the Deutsche Forschungsgemeinschaft (DFG) – Project number 130725592. The High-pressure-freezer HPM100, Leica (CW) was funded by the Deutsche Forschungsgemeinschaft (DFG) – Project number 257917528 for freezing endbulbs of Held. The authors gratefully acknowledge the computing time granted the Resource Allocation Board and provided on the supercomputer Emmy/Grete at NHR-Nord@Göttingen as part of the NHR infrastructure. The calculations for this research were conducted with computing resources under the project nim00020.

## Author Contributions

CP, LCS, LF, and WM conceived the project, CP, WM, BHC, CW, and NB supervised it. LF and SM implemented the methodology. LF, LCS, FSM, JNB, YK, and AMS curated, annotated, and processed the data. LF, LCS, YK, BHC, and WM analyzed the morphology results in FIB-SEM and electron tomography data. LF visualized the results and designed the figures. LF and CP wrote the initial draft of the manuscript with input from all authors. All authors read, edited, and approved the final manuscript.

## Supplementary Material

**Supplementary Figure 1:**
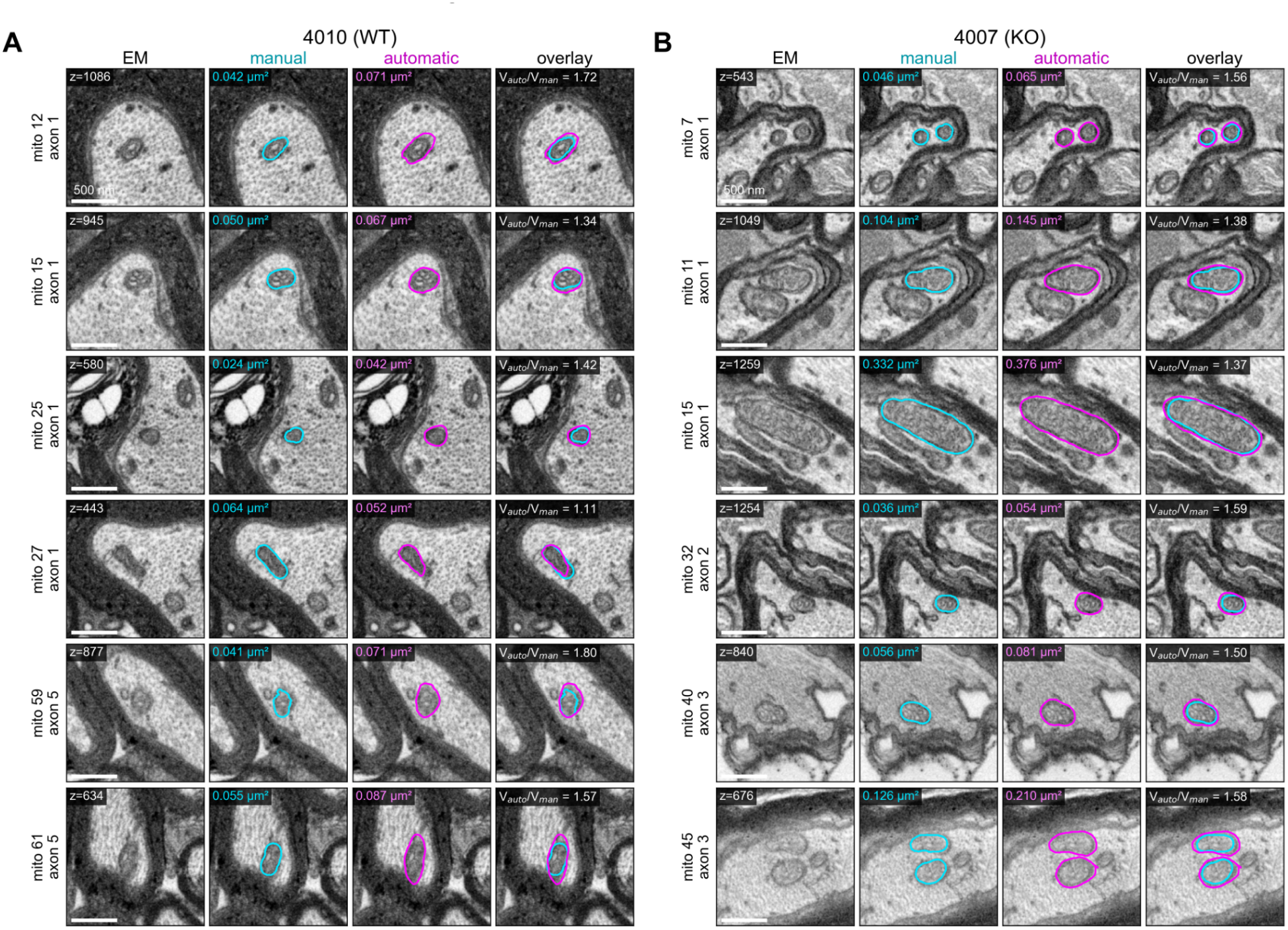
Comparison of manual and automatic mitochondria segmentation. Representative mitochondria from (A) a wild-type (WT, animal 4010) and (B) a knockout (*Plp*-deficient, animal 4007) volume, six matched mitochondria per animal. Each row shows one mitochondrion (mito and axon IDs at left) on its centroid slice (z index, top left of the EM panel). Columns from left to right: raw EM; manual segmentation (IMOD, cyan); automatic segmentation (magenta); overlay of both outlines. Values in the manual and automatic panels give the cross-sectional area of the mitochondrion in the displayed slice. The value in the overlay panel gives the ratio of 3D volumes, automatic over manual (V_auto_ / V_man_). Crops are 1.5 × 1.5 µm at a pixel size of 5 nm. Scale bars, 500 nm.

**Supplementary Figure 2:**
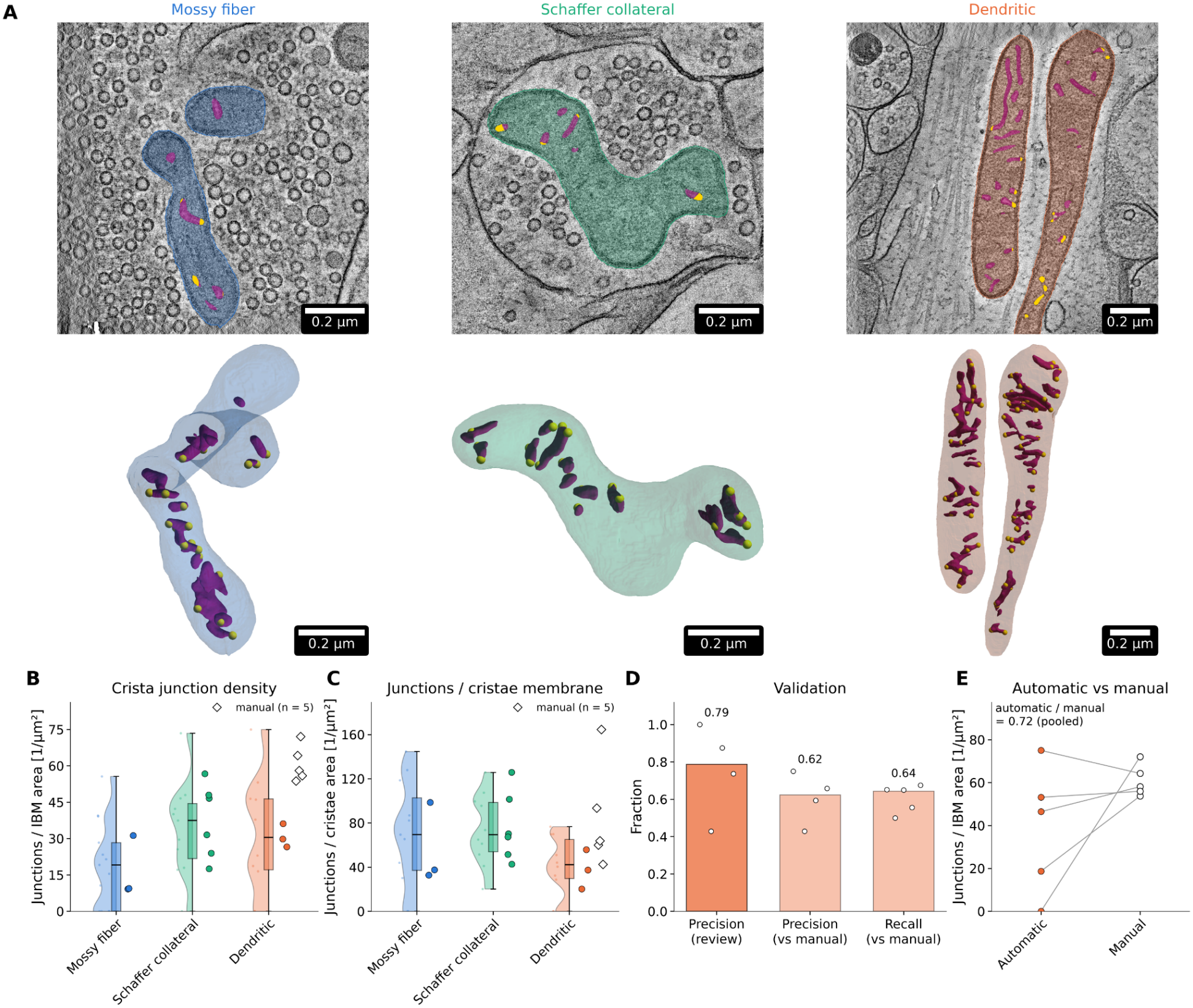
Automated detection of crista junctions. (A) Example mitochondria from a mossy fiber (MF) bouton, a Schaffer collateral (SC) bouton and a dendrite. Top, tomographic section (average of 5 slices) with mitochondria, cristae (magenta) and detected junctions (yellow); bottom, 3D rendering. (B) Junction density on the inner boundary membrane (IBM) and (C) junctions per cristae membrane area. All junction metrics use only the IBM whose normal points more than 30° away from the z axis; junctions on the top and bottom surfaces cannot be verified due to the missing wedge. In C, junctions on the whole IBM are extrapolated from this zone. Half violins and boxes, per-mitochondrion distributions (median, IQR, whiskers 1.5× IQR); large points, per-tomogram means. Open diamonds, blind manual annotation of five dendritic mitochondria by an expert, including only junctions verifiable without doubt (a lower bound). n = 34 mitochondria from 12 tomograms of one animal (MF 13/3, SC 11/6, dendritic 10/3). (D) Validation on the five annotated mitochondria (85 automatic, 118 manual junctions). Precision (review), fraction of automatic junctions the expert verified on inspection; precision and recall (vs manual), agreement with the blind annotation, matching a manual point to a detected junction if it lies within 20 nm of the junction region (0.47 and 0.36 if measured to the region’s centre). Bars, pooled; circles, per mitochondrion. (E) Junction density per mitochondrion, automatic vs manual (automatic/manual = 0.72, pooled). Values are descriptive; no statistical tests were performed.

